# Long-read sequencing reveals recurrent and tissue-specific somatic variants in adult mouse tissues

**DOI:** 10.64898/2026.12.09.772496

**Authors:** Federico Ansaloni, Alessandro Simi, Marco Antinucci, Edoardo Henzen, Yeraldin Castillo de Spelorzi, Diego Vozzi, Giovanni Spirito, Damiano Mangoni, Francesca Persichetti, Remo Sanges, Luca Pandolfini, Stefano Gustincich

**Affiliations:** Center for Human Technologies, Non-coding RNAs and RNA-based therapeutics, Istituto Italiano di Tecnologia (IIT), Via Enrico Melen 83, 16152 Genova, Italy; Genomics Facility, Istituto Italiano di Tecnologia (IIT), Via Enrico Melen 83, 16152 Genova, Italy; Center for Clinical and Computational Genomics, Non-coding Genome, Istituto Italiano di Tecnologia (IIT), Aosta, Italy; Department of Health Sciences, University of Piemonte Orientale "A. Avogadro", Novara, Italy; Area of Neuroscience, International School for Advanced Studies (SISSA), Trieste, Italy

**Keywords:** somatic mosaicism, somatic variation, recurrent variations, long-read sequencing, simple repeats

## Abstract

Somatic mosaicism in non-tumor cells has been suggested to play a major role in driving cellular diversity. Yet, most studies have focused on single-nucleotide variants and have relied on short-read sequencing technologies. As such, the landscape of somatic variation across tissues and individuals remains poorly characterized. Here, by using long-read whole-genome sequencing, we investigated somatic variants across neural (cortex and hippocampus) and non-neural (kidney) tissues from adult C57BL/6N mice.

We identified a total of 124,049 candidate somatic variant loci across our cohort of five mice and found that these segregate into two major classes. The first class consisted of 82,641 tissue-specific variants that were largely private to individual animals and predominantly represented by break-end rearrangements. The second class consisted of 33,637 variants shared across all the analyzed tissues and mostly composed of 20-30 bp nano-deletions. Notably, 8,164 of these common somatic variants were detected recurrently in all mice and were enriched in simple repeat sequences, supporting the existence of genomic regions that are particularly prone to somatic variation. Genes associated with both tissue-specific and recurrent variants were enriched for neuronal gene ontology terms, irrespective of the tissue in which the variants were detected.

These results reveal distinct patterns of somatic variation in adult mouse tissues and identify simple repeats as candidate hotspots of recurrent somatic variability.

## Introduction

The discovery of somatic variations in non-tumor cells has fundamentally changed our view of genome stability, unveiling the existence of previously unsuspected somatic variation in adult tissues. This led to the concept that individual organisms are genetic mosaics composed of cells carrying distinct genomes. Most current knowledge of somatic mosaicism derives from studies of single-nucleotide variants (SNVs). Indeed, over the past decade, advances in bulk and single-cell sequencing technologies have demonstrated that somatic SNVs arise during embryonic development and continue to accumulate during aging in both proliferative and postmitotic cells, potentially influencing disease susceptibility (Fasching et al. 2021; Bae et al. 2018, 2022; Bizzotto et al. 2021; Moore et al. 2021; Campbell et al. 2015; Waldvogel et al. 2024). In the nervous system, somatic SNVs have attracted particular attention because of the extraordinary cellular diversity of the brain and the long lifespan of post-mitotic neurons. Indeed, analyses of human and mouse brains have shown that somatic SNVs accumulate during aging, contributing to genomic diversity in healthy tissues (Bae et al. 2018; Baillie et al. 2011; Evrony et al. 2012; McConnell et al. 2013; Luquette et al. 2022; Ganz et al. 2024; Abascal et al. 2021), but also to neurodevelopmental disorders, epilepsy, and neurodegeneration (McConnell et al. 2017; Lee et al. 2012; Koh and Lee 2018; Rodin et al. 2021; Jamuar et al. 2014; Chung et al. 2023; Poduri et al. 2012; Baldassari et al. 2019; Miller et al. 2021; Lodato et al. 2018; Kim et al. 2022).

Yet, beyond SNVs, somatic variation can also take the form of short insertions and deletions (INDELs), copy-number variants (CNVs), structural variants (SVs), chromosomal aberrations and transposable element (TE) insertions (Baillie et al. 2011; Evrony et al. 2012; McConnell et al. 2013; Luquette et al. 2022; Rohrback et al. 2018; Sun et al. 2024; Turan et al. 2022; Casale et al. 2022; Petrosino et al. 2022; Perrat et al. 2013). However, the prevalence, distribution and biological significance of these classes of somatic variation remain considerably less understood.

One major limitation has been the widespread reliance on short-read sequencing technologies. Although highly accurate at the single-base level, short-read approaches have reduced power to resolve complex structural variation and long haplotypes, especially in repetitive genomic regions. These limitations are particularly relevant in the context of somatic mosaicism, where variants are often present at low allele frequencies and may occur within repetitive regions of the genome. Consequently, the landscape of non-SNV somatic variants in healthy tissues remains incompletely characterized.

Long-read sequencing technologies offer new opportunities to address this challenge. By directly sequencing individual DNA molecules spanning several kilobases, long-read approaches can improve the detection of variants and facilitate the analysis of repetitive regions, providing a more complete representation of genomic variation (Nurk et al. 2022; Chaisson et al. 2015; Berlin et al. 2015; Jain et al. 2018; Miga et al. 2020). Furthermore, recent methodological advances have enabled the identification of low-frequency mosaic variants from long-read datasets (Izydorczyk et al. 2025; Paulin et al. 2025; Liu et al. 2024), opening the possibility of systematically investigating somatic variants in normal tissues.

In the present study, we used Oxford Nanopore Technologies (ONT) whole-genome sequencing (WGS) to investigate the extent of somatic SVs in adult mouse tissues. By analyzing two neural regions, cortex and hippocampus, together with kidney as a representative non-neural tissue, we generated a catalogue of candidate somatic variants across multiple animals and tissues. Our analyses reveal two distinct classes of somatic variation. The first consists of tissue-specific break-end rearrangements that are largely private to individual animals. The second consists of recurrent nano-deletions concentrated within simple repeats and shared across multiple tissues and individuals. These findings suggest that distinct mutational processes contribute to somatic structural variation and identify simple repeats as candidate hotspots of recurrent somatic mutability in the adult mouse genome.

## Results

### Identification of somatic variants in neural and non-neural tissues in adult mice

To investigate somatic SVs in adult tissues, we performed ONT direct WGS on cortex (CTX), hippocampus (HIP) and kidney (KID) samples collected from five adult C57BL/6N mice (**Fig. 1A**). Sequencing achieved an average genome coverage of approximately 45× per sample (**Supplementary Fig. S1A**).

**Fig. 1:**
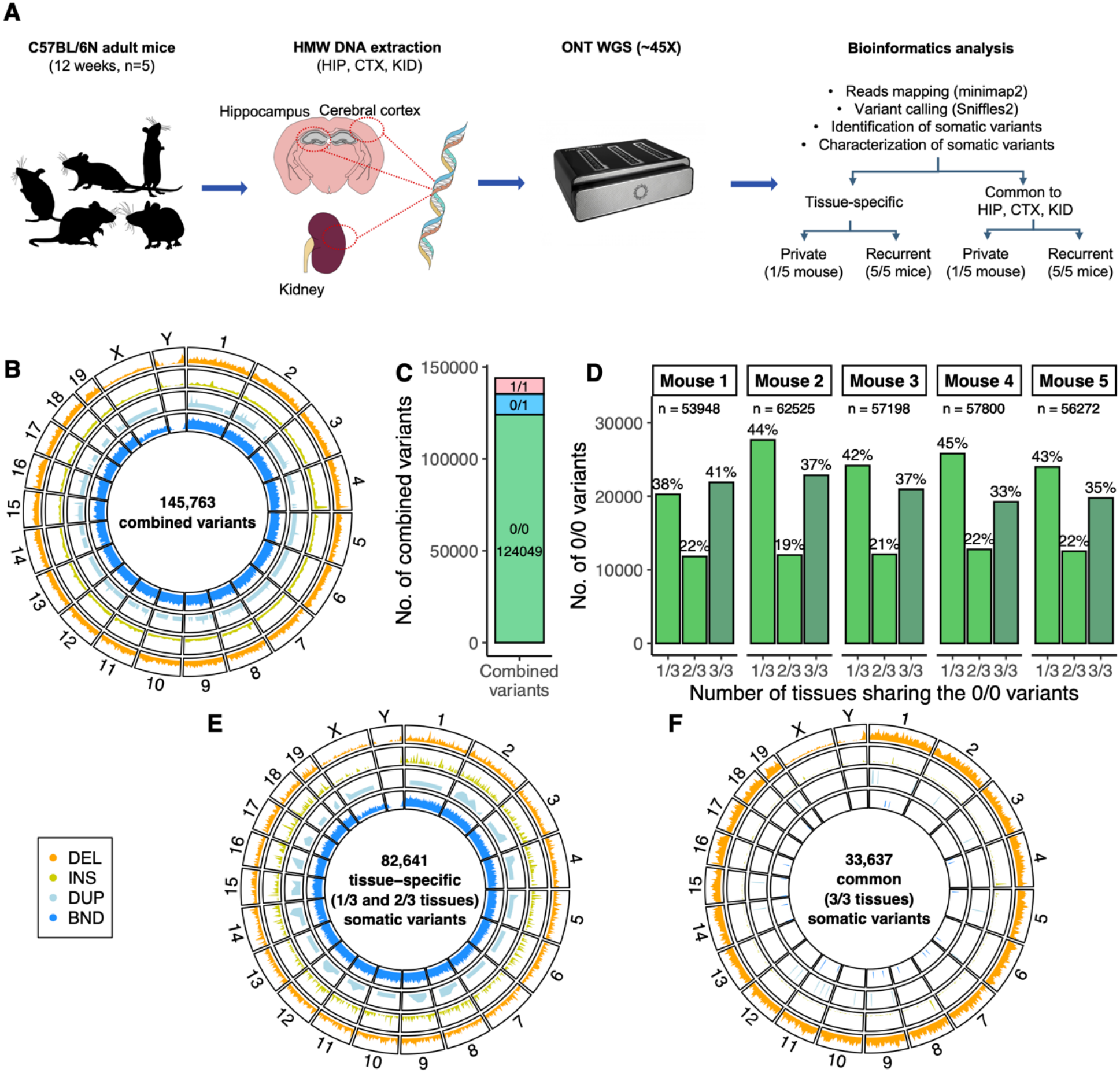
identification of somatic variants by ONT long-read sequencing in murine HIP, CTX and KID. (**A**) Schematic illustrating the experimental procedure and the computational pipeline used. (**B**) Circos plot shows the distribution of the total number of combined variants (n=145,763). Variants are colored by type (DEL=deletions, orange; INS=insertions, yellow; DUP=duplications, light blue; BND=break-end, blue). (**C**) Barplot reports the total 145,763 combined variants colored by genotype (1/1 homozygous alternative, 0/1 heterozygous, 0/0 homozygous reference). Variants were genotyped as 1/1 when classified as 1/1 in at least one sample; genotyped as 0/1 when never classified as 1/1 and classified as 0/1 in at least one sample; genotyped as 0/0 when never genotyped as 1/1 or 0/1 in any sample. (**D**) Barplots show the number of somatic (0/0) variants shared across 1, 2 or 3 tissues for each sequenced mouse. Bars are colored by classification (tissue-specific, found in 1 or 2 tissues, green; common, found in 3 tissues, dark green). (**E**) Circos plot reports the genomic distribution of the 82,641 tissue-specific combined somatic variants. (**F**) Circos plot reports the genomic distribution of the 33,637 common combined somatic variants. Color code and legend shared across **B**, **E** and **F**.

Next, we performed variant calling by means of Sniffles2, identifying an average of ∼57,000 variants per sample, including deletions (76%), insertions (15%), break-end rearrangements (BNDs) (9%) and duplications (<1%) (**Supplementary Fig. S1B**). Integration of all individual call sets generated a population-level catalogue comprising 145,763 genomic loci harboring at least one variant across the dataset (**Fig. 1B**, **Supplementary Table S1**).

Since our aim was to identify low-frequency somatic variants rather than constitutive germline variation, we applied a stringent filtering strategy to remove loci carrying heterozygous or homozygous alternative genotypes in any sample (see Methods). This yielded a final set of 124,049 candidate somatic variant loci (**Fig. 1C**; **Supplementary Table S2**).

We next wondered how these somatic variants were distributed across tissues within individual animals. Given the common developmental origin of cortex and hippocampus, we anticipated that most variants would either be restricted to a single tissue or shared preferentially between the two neural regions. As expected, approximately 40% of somatic variants were detected in only one tissue (**Fig. 1D**). However, a similarly large fraction was detected in all three analyzed tissues with, on average, nearly 25,000 candidate somatic variants per mouse shared across cortex, hippocampus and kidney (**Fig. 1D**).

This observation suggested the existence of two distinct classes of somatic variation. We therefore classified candidate somatic loci as “common” when variants were detected in all three tissues within at least one mouse, and as “tissue-specific” when variants were detected in only one or two tissues. To avoid misclassification, we excluded loci that appeared across all three tissues but in different individuals, as these exhibited neither true tissue specificity nor recurrency. Following this refinement, we identified 82,641 tissue-specific and 33,637 common somatic variant loci (**Fig. 1E, F**).

Together, these results reveal a substantial burden of somatic variation in adult mouse tissues and unexpectedly identify a large class of variants that recur across embryologically distinct organs.

### Tissue-specific variants are private to individual mice, whereas common variants display high recurrency across animals

Having identified tissue-specific and common classes of somatic variants, we next examined how frequently these variants were shared across individual animals. To this end, we determined for each somatic locus the number of mice in which the corresponding variant was detected. Variants observed in a single mouse were classified as *private*, whereas variants detected in all five mice were classified as *recurrent*.

Tissue-specific variants displayed a strikingly individual-specific pattern. Of the 82,641 tissue-specific loci, 77,615 (94%) were classified as private, being detected in only one animal, whereas fewer than 1% (325 loci) were recurrent across all five mice (**Fig. 2A**). Thus, tissue-specific somatic variation was overwhelmingly dominated by events unique to individual animals.

**Fig. 2:**
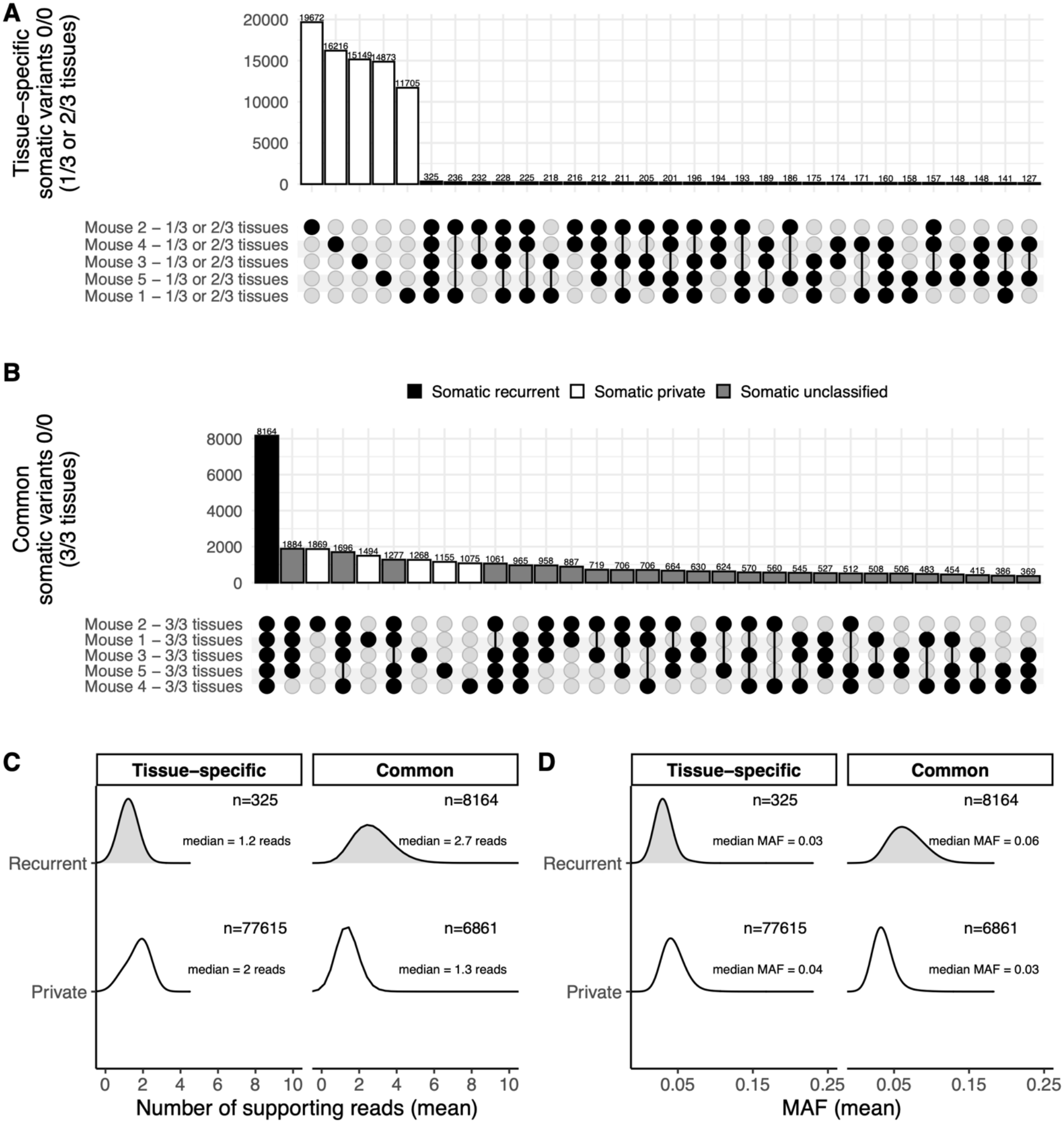
segregation of tissue-specific and common somatic variants across different individuals. (**A**) Upset plot of the tissue-specific somatic variants - *i.e.*, variants found in 1 or 2 tissues. The somatic variants found in one individual mouse were classified as “private” (white). Somatic variants found in all the sequenced (n=5) mice as “recurrent” (black) whereas all the other somatic variants are “unclassified” (dark grey). (**B**) Upset plot of the common somatic variants - *i.e.*, variants found in all three sequenced tissues. Same classification as in (A). (**C**) Number of supporting reads of the somatic variants under analysis. The number of supporting reads (ALT) is reported for the tissue-specific and common, recurrent and private, somatic variants. For somatic variants found in more than one sample, the mean value is reported. (**D**) MAF values of the somatic variants under analysis. MAF value is reported for the tissue-specific and common, recurrent and private, somatic variants. For somatic variants found in more than one sample, the mean value is reported.

In contrast, common variants exhibited substantially higher levels of recurrence. Among the 33,637 common loci, 8,164 (24%) were recurrent and detected in all tissues of all five mice, while 6,861 (20%) were private (**Fig. 2B**). The identification of thousands of recurrent loci shared across multiple animals was unexpected and suggested that a subset of genomic regions is particularly prone to accumulating somatic structural variation.

We next compared the sequencing support for each class of variants. Most tissue-specific private and common recurrent variants were supported by at least two sequencing reads, whereas tissue-specific recurrent and common private variants tended to display lower support (**Fig. 2C**). Consistent with these observations, common recurrent variants showed slightly higher minor allele frequencies (median MAF = 0.06) than the other classes of somatic variants, although all classes remained within the low-frequency range expected for mosaic events (**Fig. 2D**).

In summary, these analyses revealed two markedly different patterns of somatic variation. Tissue-specific variants were predominantly private to individual animals, consistent with stochastic mutational events occurring independently in different tissues and mice. In contrast, variants shared across tissues showed a strong tendency to recur in multiple animals, culminating in the identification of 8,164 loci carrying somatic variants in every tissue and mouse analyzed. The recurrence of these events across independent individuals suggests that specific genomic regions may act as hotspots of somatic structural variation.

### Tissue-specific somatic variants are dominated by private break-end rearrangements enriched in neural genes

We next sought to characterize the tissue-specific class of somatic variants. Because recurrent tissue-specific variants represented less than 1% of all tissue-specific loci, subsequent analyses focused on the private variants that accounted for the vast majority of this category (77,615 loci).

To define the tissue distribution of these variants, we compared each tissue against the other two tissues within individual mice. Since we observed a linear relationship between sequencing depth and total number of events identified (**Supplementary Fig. S2**), we normalized the number of somatic events to the sequencing depth of each sample. Upon normalization, we observed significantly higher numbers of tissue-specific somatic variants in neural tissues than in kidney (**Fig. 3A**, p=3.5e-02, for both comparisons). In addition, a subset of variants was detected exclusively in either hippocampus or cortex, consistent with somatic variation arising after the divergence of these two brain regions.

**Fig. 3:**
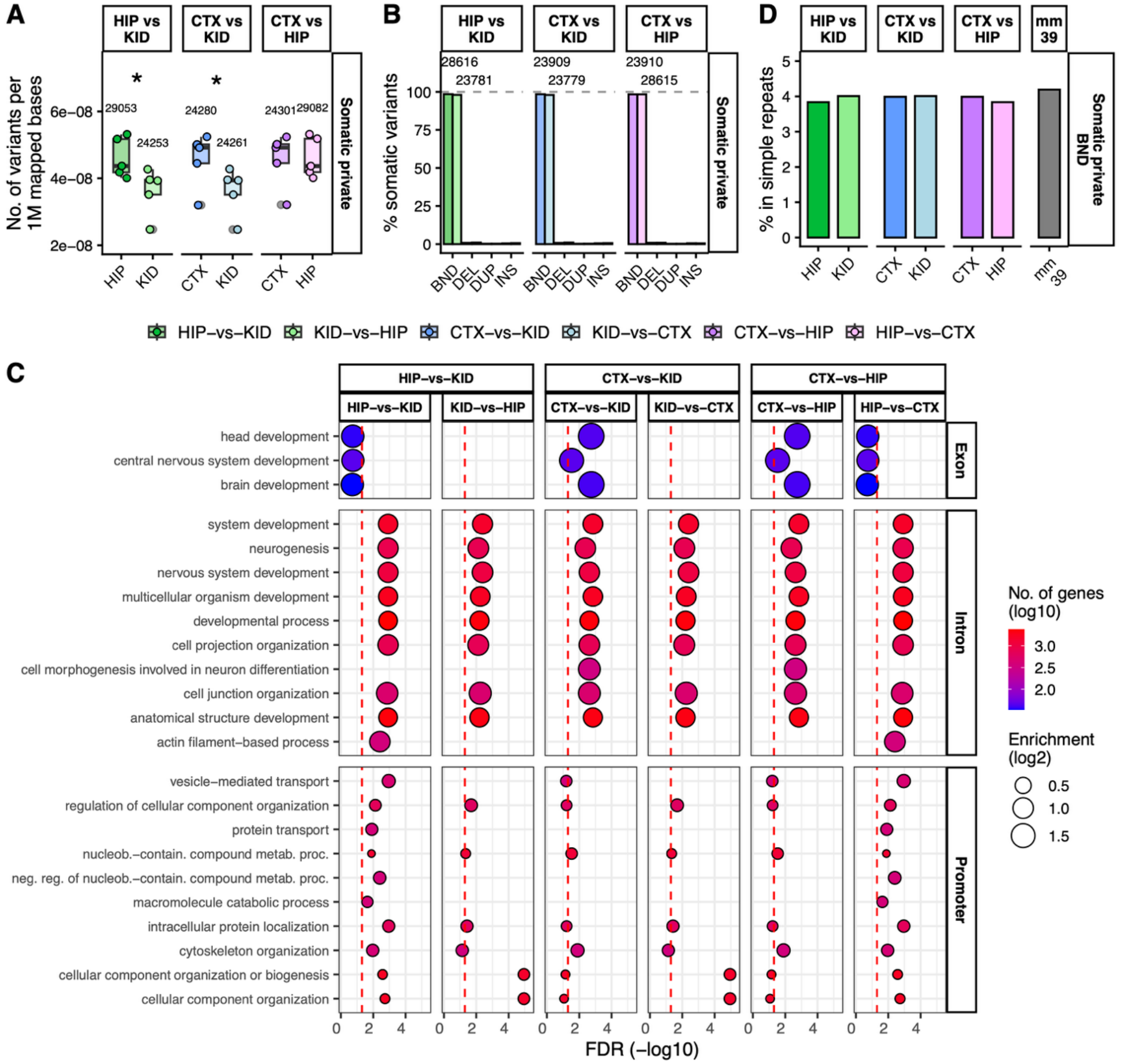
characterization of tissue-specific somatic variants. (**A**) Normalized number of tissue-specific somatic private variants. Pairwise comparisons across the three tissues under analysis were performed to identify, for each mouse, the number of variants specifically belonging to each tissue. Each dot represents a mouse. *FDR<0.05, Welch T-test. (**B**) Classification of the type of tissue-specific somatic private variants. Barplots report the share of variants belonging to each SVTYPE (BND: break-end, DEL: deletions, DUP: duplications and INS: insertions). (**C**) GO enrichment analysis of the genes associated with the tissue-specific somatic private BND. Tissue-specific somatic private variants were subdivided into exonic, intronic and promoter (+/- 3kb from the TSS). GO enrichment analysis was performed against a background composed of genes hosting somatic variants in at least one sequenced sample, regardless of the variant classification. Significant results at FDR<0.05. Only GO terms associated with >5% of the analyzed genes were tested. The 10 most significant GO terms are reported. Results were corrected by gene-length bias. (**D**) Share of tissue-specific somatic private BND breakpoints overlapping annotated simple repeats. Barplots indicate the percentage of BND breakpoints overlapping annotated simple repeats, compared with the fraction of the genome covered by simple repeats. *mm39*: portion of murine genome made up of simple repeats. Non-significant differences, test of given proportions.

We next examined the composition of tissue-specific variants. Remarkably, more than 98% of tissue-specific private variants were classified as break-end rearrangements (BNDs), whereas deletions, insertions and duplications collectively represented only a minor fraction of events (**Fig. 3B**). This finding contrasts sharply with the pattern observed for common variants (see below) and suggests that tissue-specific somatic variation is primarily driven by complex genomic rearrangements.

To investigate the genomic context of these events, we associated BND breakpoints with nearby genes and performed Gene Ontology (GO) enrichment analyses. Genes affected by exonic and intronic BNDs were significantly enriched for neuronal and developmental functions (**Fig. 3C**; **Supplementary Table S3**). Exonic BNDs were associated with genes involved in central nervous system, brain and head development, including *Atm*, *Cdh2*, *Nes*, *Nf1*, *Notch1* and *Reln*. Similarly, genes harboring intronic BNDs were enriched for processes related to neurogenesis and nervous system development, including *Bdnf*, *Snap25*, *Sox10*, *Wnt2*, *Wnt3* and *Wnt4* (**Fig. 3C**).

Notably, enrichment for neuronal GO terms was observed even in variants that were identified in intronic, but not exonic, regions in the kidney samples. The GO analyses were performed contrasting the genes of interest against a background composed of genes hosting somatic variants in at least one sequenced sample and correcting the results for gene-length derived bias. Hence, these results indicate that neural-associated genes accumulate somatic structural variation independently of the tissue in which they are expressed, suggesting that the observed enrichment is not due to tissue-specific transcriptional activity, but it might reflect selected genomic features specific to neural loci.

We next explored whether tissue-specific BNDs preferentially occurred in repetitive genomic regions or in specific genomic features. Tissue-specific BNDs were not enriched in simple repeats compared with their expected genomic occupancy (**Fig. 3D**). Similarly, relative to randomly shuffled intervals, tissue-specific BNDs were not enriched in TE families (**Supplementary Fig. S3A**) or genomic features (**Supplementary Fig. S3B**).

Together, these results indicate that tissue-specific somatic variation is largely composed of private break-end rearrangements that occur more frequently in neural tissues and that preferentially affect genes associated with neuronal functions.

### Recurrent common variants are nano-deletions concentrated in simple-repeat hotspots

We next investigated the molecular features of common somatic variants, defined as variants detected across all three analyzed tissues. Unlike tissue-specific variants, which were predominantly private to individual animals, common variants frequently recurred across multiple mice. In particular, 8,164 loci carried somatic variants in every tissue and every mouse analyzed (**Fig. 4A**), suggesting the existence of genomic regions that are repeatedly targeted by somatic variation.

**Fig. 4:**
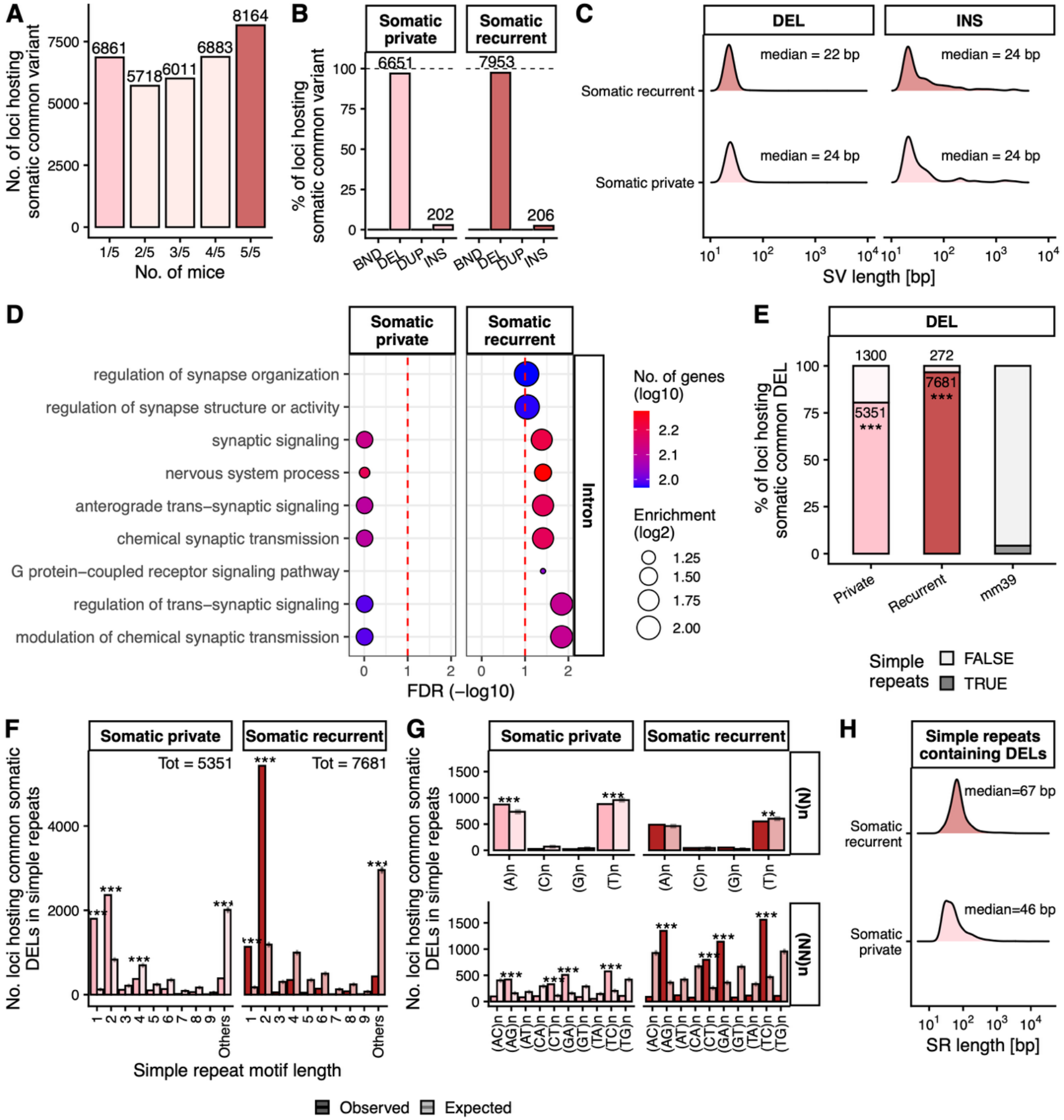
characterization of common somatic variants. (**A**) Number of genomic loci hosting common somatic variants. Barplots indicate the number of variants for private common variants (1/5, pink), recurrent common variants (5/5, red) and other variants found in 2, 3 or 4 mice (light pink). Since, by definition, common variants are found in multiple tissues, we counted the number of loci each variant occurs in, rather than the total number of variants. (**B**) Classification of the loci hosting somatic common private or recurrent variants. Barplots indicate the share of loci hosting variants belonging to each SVTYPE (BND: break-end, DEL: deletions, DUP: duplications and INS: insertions). (**C**) Length of the common somatic private or recurrent DEL and INS. (**D**) GO enrichment analysis of the genes associated with common somatic private or recurrent DEL. Common somatic were subdivided in exonic, intronic and promoter (+/- 3kb from the TSS). The GO analysis was performed using a background composed of genes hosting somatic variants in at least one sequenced sample, regardless of the variant classification and correcting for gene-length biases. Significant results at FDR<0.1. Only GO terms associated with >5% of the genes under analysis were tested. (**E**) Share of loci hosting common somatic private or recurrent DEL overlapping annotated simple repeats. *mm39*: portion of murine genome made up of simple repeats. Darker colors indicate overlap with simple repeats (“TRUE”), lighter colors indicate no overlap (“FALSE”). ***p<0.001, test of given proportions. (**F**) Number of loci hosting common somatic private or recurrent DEL overlapping different classes of simple repeats. Barplots indicate the number of loci hosting common somatic DEL overlapping simple repeats of different motif length (1=N_n_, 2=NN_n_,..). Expected distributions were obtained by randomly shuffling each DEL inside simple repeats across the genome 1,000 times. *FDR<0.05, ** FDR <0.01, *** FDR <0.001, Z-test. (**G**) Classification of the motifs of the mono-(N_n_) and di-nucleotide (NN_n_) simple repeats overlapping loci hosting common somatic DEL. Barplots indicate the number of loci hosting common somatic DEL associated with each mono- and di-nucleotide combination. Only motifs found in at least 1% of the analyzed DEL were plotted. Statistics were calculated as in (F). (**H**) Length distribution of the simple repeats hosting common somatic private or recurrent DEL. In all the relevant panels, bars of expected distributions indicate mean +/- standard deviation.

To understand the nature of these recurrent events, we first examined their structural composition. Regardless of whether they were classified as private or recurrent, approximately 97% of common variants were deletions, whereas insertions accounted for only a minor fraction of loci (**Fig. 4B**). Furthermore, the size distribution of these variants was remarkably constrained, with most deletions measuring approximately 20-30 bp in length (**Fig. 4C**). We therefore refer to these events as *nano-deletions*.

The predominance of nano-deletions sharply contrasted with the tissue-specific variant class, which was almost entirely composed of break-end rearrangements. These observations suggest that common and tissue-specific variants arise through distinct mutational processes and affect different classes of genomic loci.

To investigate the genomic context of common variants, we focused subsequent analyses on deletions, given their overwhelming prevalence. Annotation of the affected loci revealed a modest enrichment within intronic and intergenic regions (**Supplementary Fig. S4A**). Gene Ontology analyses of genes harboring intronic recurrent nano-deletions identified significant enrichment for neuronal functions, including regulation of synapse organization, synaptic signaling and nervous system process (**Fig. 4D**; **Supplementary Table S4**). Representative genes included *Cux2*, *Gabrb2*, *Mef2c*, *Nf1*, *Nrg3*, *Shank2* and *Snap25*. Notably, this enrichment was observed despite the presence of these variants in both neural and non-neural tissues, mirroring the pattern previously observed for tissue-specific BNDs.

We next wondered whether recurrent nano-deletions were associated with specific genomic features that might explain their repeated occurrence across independent animals. Strikingly, 97% of recurrent nano-deletions overlapped annotated simple repeats, which make up approximately 4% of the mouse genome (**Fig. 4E**, p<0.001). Even private common deletions showed strong enrichment, with approximately 80% occurring within simple repeats (p<0.001). Thus, overlap with simple repeats emerged as the dominant feature of this class of somatic variants.

Further characterization of repeat architecture revealed significant enrichment of mono- and dinucleotide repeat motifs among loci carrying common nano-deletions (**Fig. 4F**). In particular, recurrent events preferentially occurred within AG/GA and CT/TC repeat tracts (**Fig. 4G**). The affected repeats were typically 45-70 bp long (**Fig. 4H**), indicating that the observed nano-deletions frequently removed a substantial fraction of the repeat sequence.

Taken together, these findings identify a distinct class of somatic variation characterized by recurrent 20-30 bp deletions concentrated within simple repeats. The recurrence of these events across multiple tissues and animals, together with their strong association with specific repeat architectures, suggests that simple repeats represent hotspots of somatic structural variation in the adult mouse genome.

Finally, we tested whether we could detect somatic retrotransposition events in our ONT dataset. Using *tldr* (Ewing et al. 2020), we identified 122 *bona fide de novo* retrotransposon insertions (RTEI), most of which occurred in intergenic (67%) or intronic (25%) regions and were mostly made up of evolutionarily young LINE-1 element insertions (92%, n=111) (**Supplementary Fig. S5A-C**). Unlike the other somatic variants identified, very few somatic RTEI were shared across tissues or recurrent across mice (**Supplementary Fig. S5D**). The sole exception was a full-length LINE-1 insertion affecting an intronic region of the gene *Gm21119*, an ankyrin repeat gene usually expressed in the testis (**Supplementary Fig. S5D**).

### Orthogonal validation supports a subset of ONT-derived somatic variants and confirms repeat-associated nano-deletions

Because recurrent nano-deletions were strongly enriched within simple repeats, we sought to evaluate the robustness of the somatic variants identified by the ONT-based pipeline. To this end, we generated ultra-deep (300×) PCR-free Illumina WGS data from one cortex sample previously analyzed by ONT (mouse #2, CTX) and independently called variants using *manta*.

Comparison of the two datasets revealed that 4.3% (460/10,819) of ONT-derived somatic variants were also identified in the Illumina dataset, whereas 28.8% (1,968/6,840) of germline variants were independently detected by both approaches (**Fig. 5A**; **Supplementary Table S5**). Although these validation rates are modest, they are consistent with the greater difficulty of detecting low-frequency somatic SVs relative to constitutive germline variation.

**Fig. 5:**
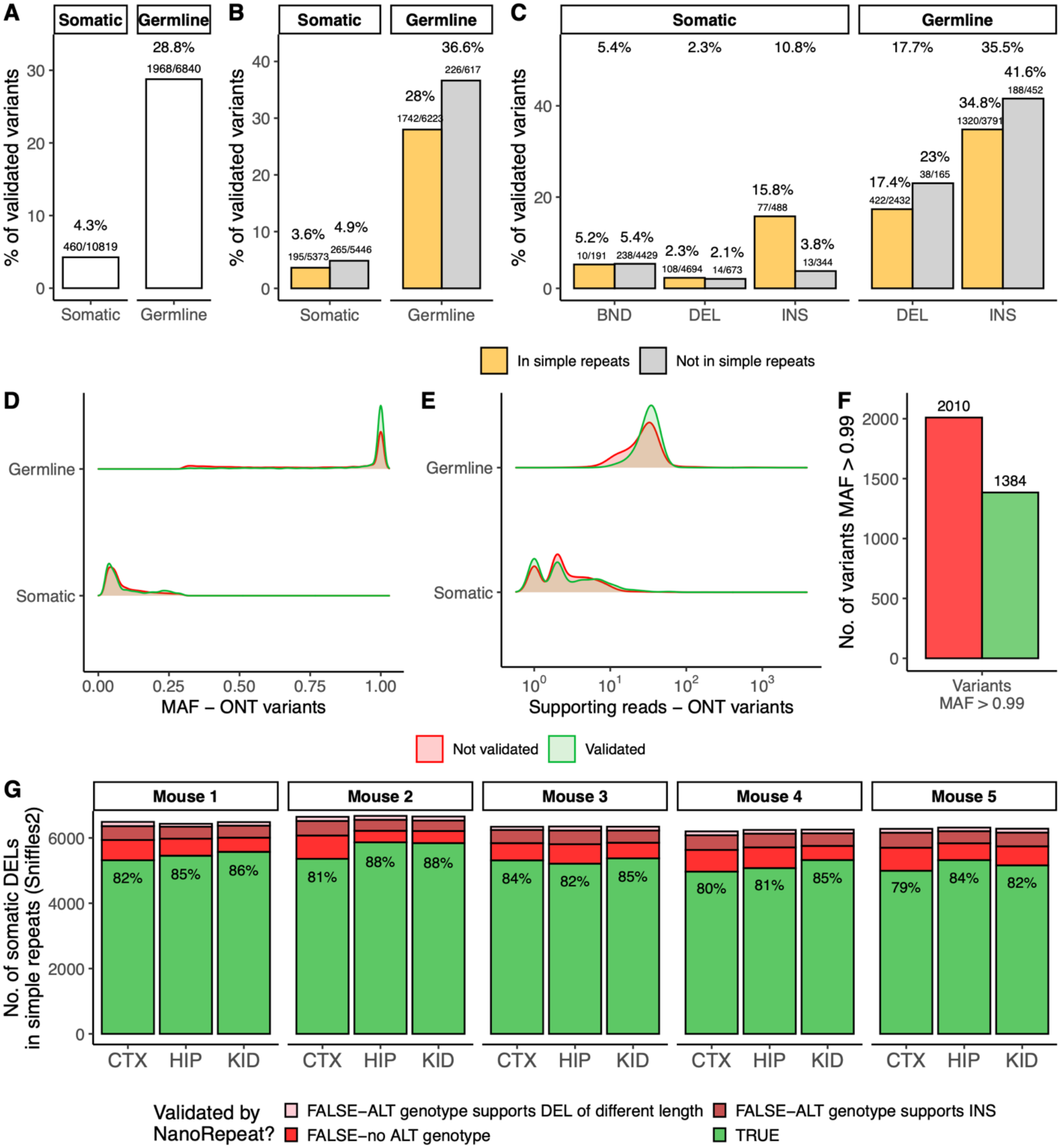
validation of ONT somatic variants by Illumina ultra-deep WGS and NanoRepeat. (**A**) Percentage of validated ONT variants in the CTX sample from mouse #2. Validation percentage and raw number of validated events are reported above each bar. (**B**) Percentage of validated ONT variants inside (yellow) and outside (grey) simple repeats. (**C**) Percentage of validated ONT variants inside (yellow) and outside (grey) simple repeats, for each type of variant (BND: break-end, DEL: deletions, DUP: duplications and INS: insertions). Validation percentage and raw number of validated events are reported above each bar. Validation rates for each type of variant, regardless of their localization compared to simple repeats are reported in the top section of the plot. (**D**) Distribution of the MAF values associated with each ONT germline and somatic variants. Validated variants are colored in green, the non-validated ones in red. (**E**) Distribution of the number of reads supporting each ONT germline and somatic variants. Validated variants are colored in green, the non-validated ones in red. (**F**) ONT germline variants associated with MAF values >0.99 (n=3,394). Validated variants are colored in green, the non-validated ones in red. (**G**) Validation of the bioinformatics identification of somatic DEL in simple repeats. Barplots indicate, for each sequenced sample, the number of somatic DEL in simple repeats identified by *Sniffles2* that was: i) successfully validated by *NanoRepeat* (green), ii) not validated due to lack of detection of any alternative genotype by *NanoRepeat* (red), iii) not validated as *NanoRepeat* detected somatic INS instead of somatic DEL (brown) and iv) not validated as *NanoRepeat* successfully detected somatic DEL, however, DEL length is not consistent between *Sniffles2* and *NanoRepeat* (pink). “Not consistent” means that the somatic DEL identified by *Sniffles2* elongated by +/- 3 standard deviation of the variant length did not overlap the somatic DEL detected by *NanoRepeat* elongated by +/- 3 standard deviation of the variant length.

We next examined whether localization within simple repeats influenced validation rates. Somatic variants located inside and outside simple repeats showed comparable validation frequencies (3.6% and 4.9%, respectively; **Fig. 5B**). Similar trends were observed when variants were analyzed according to variant class (**Fig. 5C**). Importantly, repeat-associated variants were not systematically less likely to be validated than variants located elsewhere in the genome.

To determine whether validation success depended on variant confidence, we compared minor allele frequencies (MAF) and read support between validated and non-validated variants. Neither parameter showed substantial differences between the two groups (**Fig. 5D, E**), indicating that Illumina concordance could not be readily explained by local sequencing depth or variant allele frequency alone. Notably, even among high-confidence germline variants supported by near-complete alternative allele frequencies (MAF > 0.99), a substantial fraction was not recovered by the Illumina-based analysis (**Fig. 5F**), highlighting the limited overlap between variant callsets generated by distinct sequencing technologies and analytical pipelines.

We next sought an independent validation strategy of nano-deletions specifically tailored to repeat-length variation. We therefore re-analyzed all simple-repeat loci carrying somatic deletions using *NanoRepeat*, an independent computational validation tool designed to quantify repeat expansions and contractions directly from long-read sequencing data.

*NanoRepeat* independently supported the majority of repeat-associated deletions identified by Sniffles2. Across samples, 83% of somatic deletions detected by Sniffles2 were also identified by *NanoRepeat* (**Fig. 5G**). Among the remaining loci, most discrepancies reflected either the absence of a detectable alternative allele (8.5%) or differences in the inferred direction of the event (expansion versus contraction, 6.2%), whereas only a small fraction (∼2%) corresponded to substantial disagreements in estimated variant size.

To further validate the robustness of the somatic variants called within simple repeat regions, we sought to estimate the background technical noise due to artefacts at any step of our pipeline, from base calling to variant calling. To this end, we simulated *in silico* a batch of ONT WGS reads from the mouse reference genome, matching the coverage and mean read length of mouse #2, CTX sample. By applying on these synthetic sequences the identical pipeline used for experimental data, from base calling to variant calling, we identified only 12 variants, 9 of which were classified as somatic (**Supplementary Table S6**). All the 12 variants overlapped simple repeats, most frequently the trinucleotides TTA (5/12) and TAT (2/12). Notably, 8 of the 12 variants were located on chrY, whereas only ∼1% of the variants in the real dataset mapped to chrY. The remarkable disproportion in the number of somatic events overlapping simple repeats identified by our analysis of mouse data (5,805 *ex vivo* versus 12 *in silico*), suggests that most of these events are real biological events and not due to technical artefacts.

Together, these analyses provide orthogonal support for a substantial subset of ONT-derived somatic variants and demonstrate that most repeat-associated nano-deletions can be recovered using an independent long-read analytical framework and are unlikely to arise from technical artefacts. These findings support the interpretation that recurrent contractions of simple repeats represent a genuine feature of the dataset rather than a calling artefact specific to a single software pipeline.

## Discussion

In this study, we used long-read whole-genome sequencing to investigate somatic variation across neural and non-neural tissues of adult mice. Our analyses identified more than 120,000 candidate somatic variant loci and revealed two markedly distinct patterns of somatic variation. Tissue-specific variants were predominantly composed of private break-end rearrangements, whereas variants shared across tissues frequently recurred across animals and were dominated by short deletions concentrated within simple repeats. Together, these observations suggest that somatic structural variation in healthy tissues cannot be described as a single phenomenon but instead comprises multiple classes of events characterized by different patterns of recurrence, tissue distribution and genomic localization.

The most unexpected finding of this study was the identification of 8,164 loci carrying recurrent somatic variants in every tissue and animal analyzed. At first glance, the presence of the same somatic event across embryologically distinct tissues, such as brain and kidney, might suggest that these occurred at an early developmental stage, prior to gastrulation, when the three embryonic layers are specified. However, the low allele frequencies (median MAF=6%) and limited read support (median=2.7) associated with these variants are difficult to reconcile with variants arising prior to germ-layer specification, which would be expected in substantially larger cellular fractions. Instead, our data favor an alternative explanation in which the very same genomic loci are repeatedly targeted by somatic variation in independent cells and tissues. According to this hypothesis, recurrence does not reflect common ancestry between cells carrying the variants but rather an increased propensity of specific genomic regions to undergo somatic structural change. Several observations support this interpretation. First, recurrent variants shared similar features: they all measured approximately 20-30 bp. Second, recurrent variants targeted similar genomic loci: nearly all the recurrent deletions overlapped simple repeats, despite these elements occupying only a small fraction of the mouse genome. Third, recurrent events preferentially involved specific repeat architectures, particularly AG/GA and CT/TC di-nucleotide repeats. Together, these findings suggest that simple repeats may represent genomic substrates that are intrinsically prone to somatic structural variation.

This is of particular interest considering the well-established role of short tandem repeats (STRs) in human diseases (Rajan-Babu et al. 2024; Tanudisastro et al. 2024; Cerminara et al. 2026). Indeed, germline and somatic expansions and contractions of STRs are responsible for more than 60 inherited disorders, including Huntington’s disease, fragile X syndrome, myotonic dystrophy, and several spinocerebellar ataxias (Rajan-Babu et al. 2024). In these conditions, repeat instability can alter gene expression, RNA processing, protein function, or genome stability, ultimately leading to severe pathological consequences. Although the repeat contractions identified in our study are considerably smaller than the large pathogenic expansions typically associated with repeat expansion disorders, our findings suggest that simple repeats may represent intrinsically dynamic genomic elements in somatic tissues. In this context, recurrent somatic nano-deletions may reflect a previously unrecognized form of STR instability occurring in healthy tissues.

In addition, it is worth noting that the enrichment of somatic variation in simple repeats is not restricted to adult tissues. In our previous work (Simi et al. 2023), we surveyed the somatic variant landscape of the developing mouse cerebral cortex at E14.5 in CD-1 strain mice by ultra-deep short-read WGS (∼170X) and found that up to 75% of the somatic INDELs overlapped annotated simple repeats. The evidence that the same pattern emerges across different developmental stages and mouse strains, and it can be detected using multiple sequencing technologies and variant calling pipelines further supports the conclusion that these somatic variants are real biological signals.

In contrast to recurrent repeat-associated deletions, tissue-specific variants exhibited a completely different pattern. These variants were almost exclusively composed of break-end rearrangements and were private to individual animals. Such features are consistent with stochastic mutational events occurring independently in different tissues and individuals. The scarcity of recurrent tissue-specific variants further suggests that complex rearrangements do not preferentially target a restricted set of genomic loci but instead arise sporadically throughout the genome.

Despite their contrasting mutational profiles, both classes of somatic variants shared a common, intriguing, feature. Genes associated with tissue-specific break-end rearrangements and recurrent nano-deletions were enriched for neuronal and developmental functions. Importantly, these developmental and neuronal enrichments were observed in adult mice and even in variants identified in kidney samples, indicating that this phenomenon is not simply driven by developmental stage and tissue-specific gene expression programs. One possible explanation is that neural genes represent particularly large genomic targets and are therefore more likely to accumulate structural variation (Gabel et al. 2015; Soheili-Nezhad et al. 2021). To mitigate this possibility, GO analyses were performed using as background all genes harboring somatic variants in the dataset and correcting the results for any sort of gene-length biases, confirming the enrichment of neuronal genes. Nevertheless, the recurrent association between somatic variation and genes involved in neuronal development warrants further investigation.

The functional consequences of the variants identified here remain uncertain. Most recurrent nano-deletions occurred within intronic or intergenic simple repeats, suggesting that many of these events may be neutral. Likewise, the majority of tissue-specific break-end rearrangements affected genomic regions unlikely to directly disrupt protein-coding sequences. However, the possibility that a subset of these variants influences gene regulation, cellular function, or disease susceptibility cannot be excluded. Determining the biological impact of somatic structural variation will require future studies integrating genomic, transcriptomic, and cellular phenotypes at single-cell resolution.

An important consideration concerns the technical interpretation of repeat-associated nano-deletions. Oxford Nanopore sequencing is known to present challenges in repetitive and low-complexity regions, raising the possibility that some apparent contractions could arise from sequencing or alignment artefacts. Several observations argue against a purely technical explanation. Repeat-associated variants were validated by Illumina sequencing at rates comparable to variants located elsewhere in the genome, indicating that repeat localization alone does not account for the observed patterns. More importantly, an independent analysis using *NanoRepeat* recovered the large majority of repeat-associated deletions identified by Sniffles2, arguing against artefacts specific to the variant caller. Finally, applying the same pipeline to *in silico* ONT reads simulated from the mouse reference genome at coverage and read length matched to the mouse #2 CTX sample, we identified only 12 variants overlapping simple repeats, 9 of which were classified as somatic. This argues that the somatic variants we detect in simple repeats are not merely artefacts of basecalling, mapping, or variant calling. While these analyses cannot definitively exclude all technical artefacts, they provide orthogonal support for the existence of recurrent repeat contractions in the dataset. Additional studies employing alternative long-read chemistries, synthetic benchmarking datasets, or independent experimental validation will be valuable to further assess the origin of these events.

More broadly, our findings illustrate the potential of long-read sequencing for the study of somatic mosaicism. Previous investigations have largely focused on SNVs and/or have relied on short-read technologies that are inherently limited in their ability to resolve repetitive regions and structural variation. By leveraging long-read sequencing, we identify a previously underappreciated landscape of somatic variants and reveal patterns of recurrence that would be difficult to detect using conventional approaches.

### Limitations of the study

We present for the first time an exploratory analysis of somatic structural variations in bulk adult mouse tissues using long-read sequencing. Due to the intrinsic technical shortcomings of current technologies, our study has nevertheless several limitations. We analyzed three tissues from five animals of a single strain and age, so the findings may not generalize to other genomic contexts. The variants were detected in bulk tissue at low allele frequency (median 3–6%) and low read support (median 1.2–2.7 reads), where separating rare biological events from systematic sequencing, basecalling or alignment error is intrinsically difficult. To this end, it is likely that the latest long-read sequencing chemistries will support a finer level of resolution of these variants. Orthogonal validation was limited to a single sample and to *manta*, which has limited sensitivity for variants of this size in repetitive sequence. Recurrence across animals and tissues may partly reflect locus-specific detectability, and the lower end of the 20–30 bp size range is biased by the 20 bp threshold used for variant calling. Finally, our results focus on SVs and short repeat-associated deletions only, since single-nucleotide variants cannot be called reliably at low frequency from bulk nanopore data at this depth.

## Methods

### Animals

C57BL/6N mice (Charles River) were housed at Istituto Italiano di Tecnologia (IIT). All animal procedures were approved by IIT animal use committee and the Italian Ministry of Health (Animal Study Proposal #208_O&T_Notifica) and conducted in accordance with the Guide for the Care and Use of Laboratory Animals of the European Community Council Directives. All mice were group-housed under a 12-hour light-dark cycle in a temperature and humidity-controlled environment (18-23 °C and 40-60%, respectively) with *ad libitum* access to food and water.

### DNA extraction

Tissue samples from cerebral cortex, hippocampus and kidney were dissected from 12-week-old mice (n=5). High molecular weight genomic DNA was extracted and purified using MagAttract HMW DNA Kit (Qiagen) following manufacturer’s protocol for DNA isolation from fresh tissue.

The concentration of the extracted DNA samples was determined using both Nanodrop One and Qubit DNA BR (ThermoFisher). The purity of the DNA sample was evaluated by calculating the A260/A280 and A260/A230 ratios and the Nanodrop/Qubit concentration ratios.

### Long-read sequencing

To maximize the throughput of the long-read sequencing runs, the gDNA was fragmented and homogenized using a g-TUBE shearing device (Covaris). Briefly, 5ug of DNA diluted to a final volume of 120uL in molecular-grade water were spun for 1 minute at 6’000 RPM. Then, the size distribution of the DNA fragments was assessed by micro-gel electrophoresis on the Tapestation instrument (Agilent), confirming a modal size of approximately 12kb.

Long-read genomic DNA sequencing was conducted using a PromethION 24 instrument (PRO-PRC024) following the protocol provided by Oxford Nanopore Technologies (Oxford, UK). R9.4.1 chemistry flowcells (FLO-PRO002) were utilized and sequencing libraries were prepared with the Ligation Sequencing Kit (SQK-LSK110) starting from 1µg of genomic DNA.

### Primary bioinformatic analysis - ONT

Read basecalling was performed using *Dorado* version 0.3.0 in Super-High Accuracy mode (dna_r9.4.1_e8_sup@v3.6). Reads with a Q-score exceeding 10 were selected for further analysis.

Reads were aligned with *minimap2* (Li 2018) (v2.26, parameters: *-ax map-ont*) against the *Mus musculus* genome primary assembly (GRCm39), discarding secondary alignments and reads with a mapping quality lower than 10 using *samtools* (Li et al. 2009) (v1.17, parameters: *-Sb -F 2308 -q 10*). General statistics for each sample were obtained using *samtools* “stats” command, while mean coverage distribution across the genome was calculated over 1kb tiles using *megadepth* (Wilks et al. 2021) in “--longreads” mode.

### Variant Calling - ONT

Aligned, sorted and indexed reads were used as an input for structural variant calling by means of *Sniffles2* (Smolka et al. 2024) (v2.2). Each sample was processed individually to generate variant candidates (parameters: *--minsupport 3 --minsvlen 20 --mosaic --mosaic-af-min 0.03 --mosaic-include-germline --mosaic-qc-invdup-min-length 250 --tandem_repeats tandem_rep.bed (Benson 1999)*). Then, a single variant call format (VCF) for all the tissues and replicates was obtained by running *Sniffles2* in multi-sample calling mode (*i.e.*, population calling) using as input the candidate (.snf) files generated in the previous step (parameters: *--minsupport 3 --minsvlen 20*). This led to the generation of a fully genotyped population-level VCF file listing the genomic loci of the combined variants together with the genotype, number of supporting reads and all the relevant information of the individual variants identified in each sample. Combined variants located on scaffolds or mitochondrial chromosomes were discarded from further analyses (n=1,216).

### Identification and classification of somatic variants loci - ONT

Having identified the set of combined variants, we next classified them as either somatic or germline. This was done exclusively based on the genotype of the variants associated with each genomic locus. Namely, genomic loci were classified as somatic when all the hosted variants were genotyped as 0/0, 0/1 if at least one of the hosted variants was genotyped as 0/1 and none of these genotyped as 1/1 and 1/1 if at least one of the hosted variants was genotyped as 1/1. Somatic genomic loci were then classified as *common* when the hosted variants were found in all the sequenced tissues (3/3) in at least 1 mouse, or *tissue-specific* when the hosted variants were found in only 1/3 or 2/3 tissues. The set of tissue-specific somatic genomic loci was additionally refined by discarding 7,771 combined variants that were found, albeit in different mice, in all the sequenced tissues - as they do not actually display any tissue specificity. In addition, *common* and *tissue-specific* loci were further subdivided in *private* or *recurrent* based on the degree of recurrency of the hosted variants across different mice. Genomic loci hosting variants detected in only one mouse (1/5) were defined *private*, loci hosting the same variants in all the sequenced mice (5/5) *recurrent,* and all the other loci were classified as *unclassified*. The latter were discarded from further analyses.

### Annotation of somatic loci - ONT

Somatic loci were annotated based on their overlap with genomic features, annotated TEs and annotated simple repeats.

#### Genomic features

To define the localization with respect to genomic features of each somatic locus, custom *R* code based on the libraries “*GenomicFeatures*” and “*regioneR*” was used (Lawrence et al. 2013; Gel et al. 2016). First, the genomic features contained in the gtf file were parsed by the *GenomicFeatures::makeTxDbFromGFF()* function into a TxDb object. The *GenomicFeatures* functions “*transcripts()*”, “*promoters()*”, “*exons()*”, “*fiveUTRsByTranscript()*”, “*threeUTRsByTranscript()*”, “*intronsByTranscript()*” were then applied to the TxDb object obtaining the genomic range coordinates of the murine genome (mm39) genomic features. Genomic features were defined as follows: promoter (+/- 3kb from the TSS), 5’ UTR, 3’ UTR, exon, intron, downstream (300 nucleotide downstream of the TTS). The genomic coordinates of each combined somatic event were then overlapped with the previously defined genomic features by means of “*findOverlaps()*”. In case of overlaps with multiple features, the priorities were assigned as follows: promoter, 5’ UTR, 3’ UTR, exon, intron, downstream. Somatic loci overlapping no annotated genomic features were classified as distal intergenic. To infer the statistical significance of the localization of the somatic loci respective to genomic features, the same analysis was repeated on a random set of somatic loci. Briefly, genomic coordinates of the investigated somatic loci were shuffled by using the “*shuffle()*” function of the *ChIPseeker* library (Wang et al. 2022) 1,000 times and overlapped with the genomic features as previously described. This allowed us to define the number of “Expected” observations that, when compared with the observed value, and to calculate a z-score. The z-score was then converted to p-value and FDR-corrected (Benjamini & Hochberg).

BNDs are characterized by two genomic breakpoints and are, as such, associated with two genomic intervals. Hence, to properly annotate BND, each breakpoint of each BND was individually overlapped with genomic features and the final annotation of each BND was expressed as the combination of the genomic features overlapping both breakpoints (*e.g.*, Promoter/Intron, Exon/Exon, and so on).

#### Annotated TEs

Somatic loci were then associated with TE families, based on their overlap with TE genomic coordinates as annotated by RepeatMasker. The TE annotation file for the mm39 genome version was originally downloaded from UCSC database (https://hgdownload.soe.ucsc.edu/goldenPath/mm39/database/rmsk.txt.gz), converted to bed format and parsed to select only proper TE sequences, discarding any other kind of repeat (low complexity regions, satellites, simple repeats, rRNAs, scRNAs, snRNAs, srpRNAs, tRNAs as well as repeats classified as “Unknown” or “Unspecified”). Next, the genomic coordinates of the somatic loci were overlapped with the TE coordinates by means of *bedtools intersect* (Quinlan and Hall 2010) (v2.27.0, default parameters). When a single somatic event overlapped multiple TEs, the overlap with the longest TE was selected. Finally, the number of somatic loci for each TE family (*e.g.*, L1, Alu, ERVK) was counted. Shuffling analyses, calculation of enrichment scores, relative statistical significance, and analyses of BND variants were performed as previously described in the “*<u>Genomic features</u>*” paragraph.

#### Annotated simple repeats

Somatic loci were then overlapped with simple repeats. Two different sources of simple repeat annotation were used: simple repeat annotation file deposited on UCSC (https://hgdownload.soe.ucsc.edu/goldenPath/mm39/database/simpleRepeat.txt.gz, this contains the simple repeats identified by simple repeat finder) and the simple repeats (“*Simple_repeats:Simple_repeats”*) annotated in the RepeatMasker output file. Both files were converted to bed. Then, to avoid redundancies between the two sets of simple repeats annotation, overlapping simple repeats from the two files were merged by *bedtools merge* (-d 1), hence obtaining the union of the two-annotation set.

For the generation of the panels in Fig. 3D and 4E, the somatic loci were classified as overlapping or not overlapping simple repeats. To do so, the somatic loci were overlapped with simple repeat coordinates by *bedtools intersect* imposing a minimum overlap of 20% of the length of the somatic locus (parameter: *-f .2*). For BNDs, each of the two breakpoints was represented as a 1-bp interval and tested separately.

For the generation of the Fig. panel 4F, the probability of a given somatic locus to overlap simple repeats composed by a motif of length *N* was computed. To perform this analysis, the number of somatic loci overlapping simple repeats composed by motifs of variable lengths (N_n_, NN_n_, NNN_n_, NNNN_n_, etc) was counted. To infer the statistical significance of the results, the same analysis was performed on shuffled somatic loci. To ensure that the somatic loci were shuffled inside simple repeats, *bedtools shuffle* was used imposing the shuffled region to overlap annotated simple repeats (parameter: *-incl simple_repeats.bed*). The shuffle analysis was repeated 1,000 times. Calculation of enrichment scores and relative statistical significance were performed as previously described in the “*<u>Genomic features</u>*” paragraph.

For the generation of the Fig. panel 4G, the probability of a given somatic locus to overlap any simple repeats composed by a mono- (A_n_, C_n_, G_n_, T_n_) or a di-nucleotide (AC_n_, AG_n_, AT_n_, CA_n_, etc) motif was computed. To this end, the number of somatic loci overlapping each mono- or di-nucleotide simple repeat classes was counted. Random distributions were obtained by shuffling (*bedtools shuffle*) the somatic locus coordinates within mono- or di-nucleotide annotated simple repeats. To ensure this, *bedtools shuffle* was run feeding the *-incl* parameter with a bed file composed only by mono- or di-nucleotide annotated simple repeats. The shuffle analysis was repeated 1,000 times. Calculation of enrichment scores and relative statistical significance were performed as previously described in the “*<u>Genomic features</u>*” paragraph.

### GO enrichment analyses - ONT

GO enrichment analyses were performed by GOseq (Young et al. 2010), a tool capable to correct for gene-length biases in GO analyses (*i.e.*, longer genes are more likely to host variants). GOseq was run on the genes hosting the somatic variants of interest providing as custom background the list of genes hosting at least one somatic variant in at least one sequenced sample, regardless of the variant classification (tissue-specific/common, private/recurrent/undefined) and correcting for gene length biases (*bias.data* argument of the *nullp()* function). Benjamini-Hochberg p-value correction method was used. Significant were considered the GO terms associate to at least 5% of the genes under analysis and scoring FDR < 0.05 (private BND analysis) or < 0.1 (common DEL analysis).

### Downsampling analysis

To assess whether there was a significant correlation between the number of variants detected and sequencing depth, downsampling analyses were performed on the largest sample composing the dataset. First, the BAM file previously obtained by mapping the sequencing reads to the reference genome (see “Primary bioinformatic analysis - ONT” section) was downsampled by using *samtools view* (parameters: *--subsample "0.${i}" --subsample-seed 110322* - with *i* ranging from 1 to 9). Then, variants were identified by running *Sniffles2* as previously described.

### *NanoRepeat* analysis - ONT

To assess the accuracy of the somatic nano-deletions in simple repeats identified by *Sniffles2*, *NanoRepeat* (Fang et al. 2023) was applied as an orthogonal computational approach to the ONT BAM files (parameters: *-i $bam -t bam -d ont_sup -r $genome -b ${simple_repeats} -c $threads -o $output*). Briefly, *NanoRepeat* extracts all the sequencing reads from the input BAM file (*-i $bam*) that overlap each simple repeats reported in the input bed file (*-b ${simple_repeats}*) and counts, for each sequencing read, the length of the supported expansion or contraction. Sequencing reads supporting expansions or contractions falling below Q1 − 1.5×IQR or exceeding Q3 + 1.5×IQR were considered as evidence of somatic expansions or contractions in simple repeats. The final length of the somatic variant was calculated by averaging the expansion or contraction length across all the identified reads supporting somatic events.

### TE insertion analysis - ONT

Somatic TE insertions were identified in ONT data by means of *tldr* (Ewing et al. 2020) (parameters: *-b $bam -e $te_consensus -r $genome -p $threads --color_consensus --detail_output --minreads 1 -nonref $te_reference --chroms $chroms*) using as input the TE consensus sequence provided by the developers of the tool (https://github.com/adamewing/tldr/blob/master/ref/teref.mouse.fa) and by providing as non-reference insertions a list of known TE insertions in mm10 (https://github.com/adamewing/tldr/blob/master/ref/nonref.collection.mm10.chr.bed.gz) lifted to mm39. Putative TE insertions identified by *tldr* were discarded when: i) not flagged as “PASS”, ii) no evidence of TSD identified by *tldr* and iii) overlapped known non-reference TE insertions. This reduced the number of TE insertions from 40,813 to 241. To retain only actual somatic TE insertions, the set of selected TE insertions was further filtered by retaining only the TE insertions scoring MAF<5% in all the samples under analysis - reducing the final set of *bona fide* somatic TE insertions to 122.

### Illumina sequencing

Illumina libraries were prepared starting from 250ng of genomic DNA and using the PCR-free kit (Illumina) on a Hamilton MicroLab NGS STAR platform, following manufacturer’s instructions. Short-read sequencing (150 x 2) was performed on a NovaSeq 6000.

### Primary bioinformatic analysis - Illumina

Raw sequencing reads were mapped to the *Mus musculus* reference genome primary assembly (GRCm39) by means of *pbrun fq2bam* (https://docs.nvidia.com/clara/parabricks/3.8.0/documentation/tooldocs/man_fq2bam.html) (v4.0.0, default parameter), an NVIDIA Clara Parabricks accelerated software wrapping *bwa mem* (Li and Durbin 2009) and *Picard MarkDuplicates* (Broad Institute 2019). Duplicated and unmapped reads were then discarded by *samtools view* (parameters: *-F 1028*).

### Variant Calling - Illumina

Variant calling was performed by using the tool *manta* (Chen et al. 2016) (v1.6) in both somatic (parameters: *--tumorBam $bam*) and germline mode (parameters: *--bam $bam*). To avoid discarding variants shorter than 50 bp (*manta* default), the *manta* parameter *minScoredVariantSize* was set to 15. Both the somatic and germline *manta* VCF output files were parsed by: i) making sure the BND breakpoints are always indicated in the same order (it might happen that a BND is reported twice with inverted breakpoint order) and ii) overlapping the genomic coordinates of the variants with the ones of simple repeats, following the same approach previously described. In addition, in order to make it compatible with downstream analyses, the *manta* somatic VCF file was modified by adding the following fields: genotype (GT), sample filter (FT), genotype quality (GQ), Phred-scaled likelihoods (PL), number of paired reads (PR) and number of split reads (SR).

### Validation of the ONT+*Sniffles2* variants with Illumina+*manta* variants

To define how many of the variants identified by the ONT+*Sniffles2* approach were also identified by Illumina+*manta*, the *compvcf* module of the *sansa* tool (part of the *dellytools* (Rausch et al. 2012)) was used setting to 0 both the minimum allele frequency and the minimum length of the variants to be considered in the analysis (parameters: *-m 0 -e 0 -a Illumina_manta.vcf.gz ONT_sniffles2.vcf.gz*). Prior to running *sansa*, *bgzip* and *bcftools index* (Danecek et al. 2021) were used to zip and index the input VCF files.

Since the Illumina sequencing was performed on one sample only, the ONT+*Sniffles2* variants to be compared with the Illumina+*manta* were extracted from the individual VCF file obtained by running *Sniffles2* in single mode, and not from the combined population-level VCF file. In addition, to compare homogenous set of variants, the somatic variants from *Sniffles2* (flagged as “*MOSAIC*”) were compared with the somatic variants from *manta* (tumorSV.vcf) and the germline variants from *Sniffles2* (not flagged as “*MOSAIC*”) were compared with *manta* germline variants (diploidSV.vcf). ONT+Sniffles2 variants were considered as validated by Illumina+*manta* when they were flagged as “TP” (*i.e.*, true positive) in the *sansa compvcf* output file. Note: BND variants are classified differently by *Sniffles2* and *manta*. For instance, the BNDs detected by *Sniffles2* is always classified as interchromosomal, while *manta* classifies BNDs as inter- or intrachromosomal (intrachromosomal BNDs are probably considered as deletions by *Sniffles2*). To avoid issues related to this different BND nomenclature, BNDs were not validated by using *sansa compvcf*, but a different approach was used. Namely, a given BND identified by ONT+*Sniffles2* was considered validated if one of its two breakpoints was located <1kbp away from one of the two breakpoints of a BND identified by Illumina+*manta*.

## Data access

Data and code will be released upon publication.

## Acknowledgments

We are indebted to all the members of the SG and RS laboratories and of the RNA Initiative@IIT community for thought-provoking discussions. We are grateful to the technical and administrative staff of IIT, especially to Eva Ferri and Omar Peruzzo.

This work was funded by intramural SISSA funding (RS), intramural IIT funding (SG), 5000genomes@vda (SG) and by project “National Center for Gene Therapy and Drug based on RNA Technology” (CN00000041), financed by NextGenerationEU PNRR MUR - M4C2 – Action 1.4 - Call “Potenziamento strutture di ricerca e di campioni nazionali di R&S” (CUP J33C22001130001) to SG. AS is supported by the European Union’s Horizon 2020 research and innovation program under the Marie Skłodowska-Curie grant agreement No 754490 within the MINDED project. We gratefully acknowledge Alessandro Parodi, the HPC infrastructure and the support team at Fondazione Istituto Italiano di Tecnologia.

## Authors’ contributions

Conceptualization: FA, AS, LP, RS, SG

Methodology: FA, AS, MA, EH, YCdS, DV, DM, LP

Investigation: FA, AS, MA, LP

Visualization: FA

Funding acquisition: RS, SG

Project administration: LP, RS, FP, SG

Supervision: LP, RS, SG

Writing - original draft: FA, LP, RS, SG

Writing - review & editing: all authors

## Supplementary Figures

**Supplementary Fig. S1.**
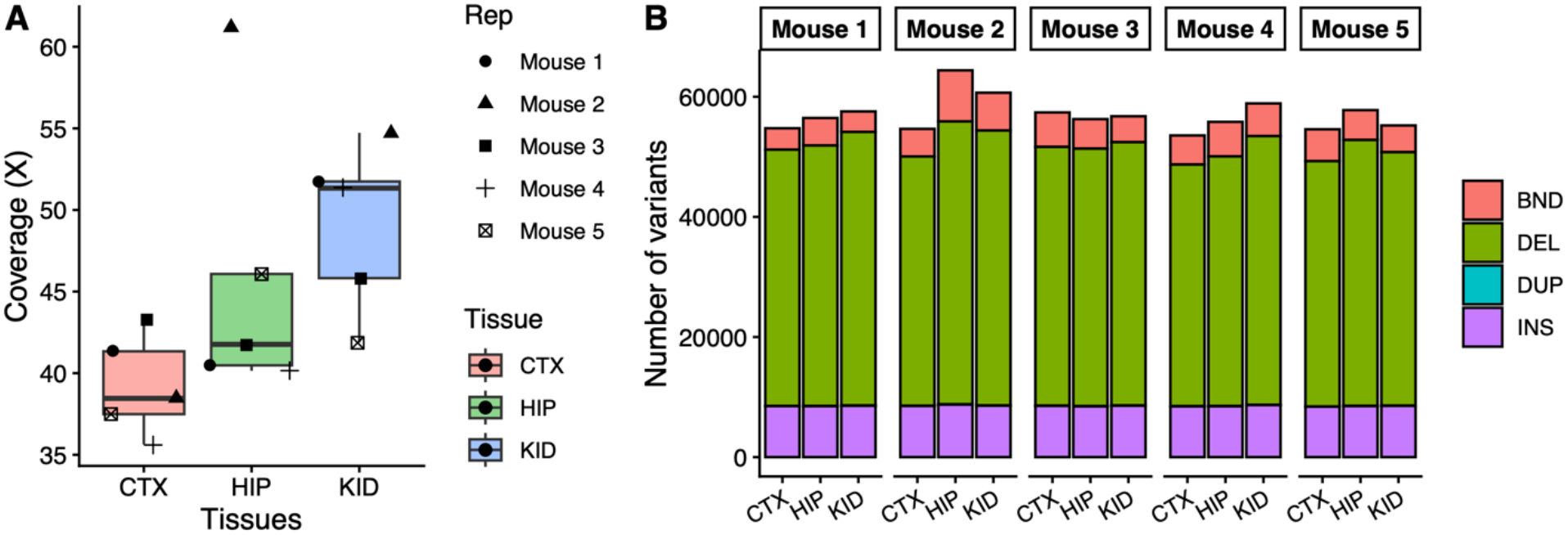
(**A**) WGS coverage for each sequenced sample (n=3 tissues; n=5 mice). (**B**) Raw number of variants identified by *Sniffles2* in each sequenced sample.

**Supplementary Fig. S2.**
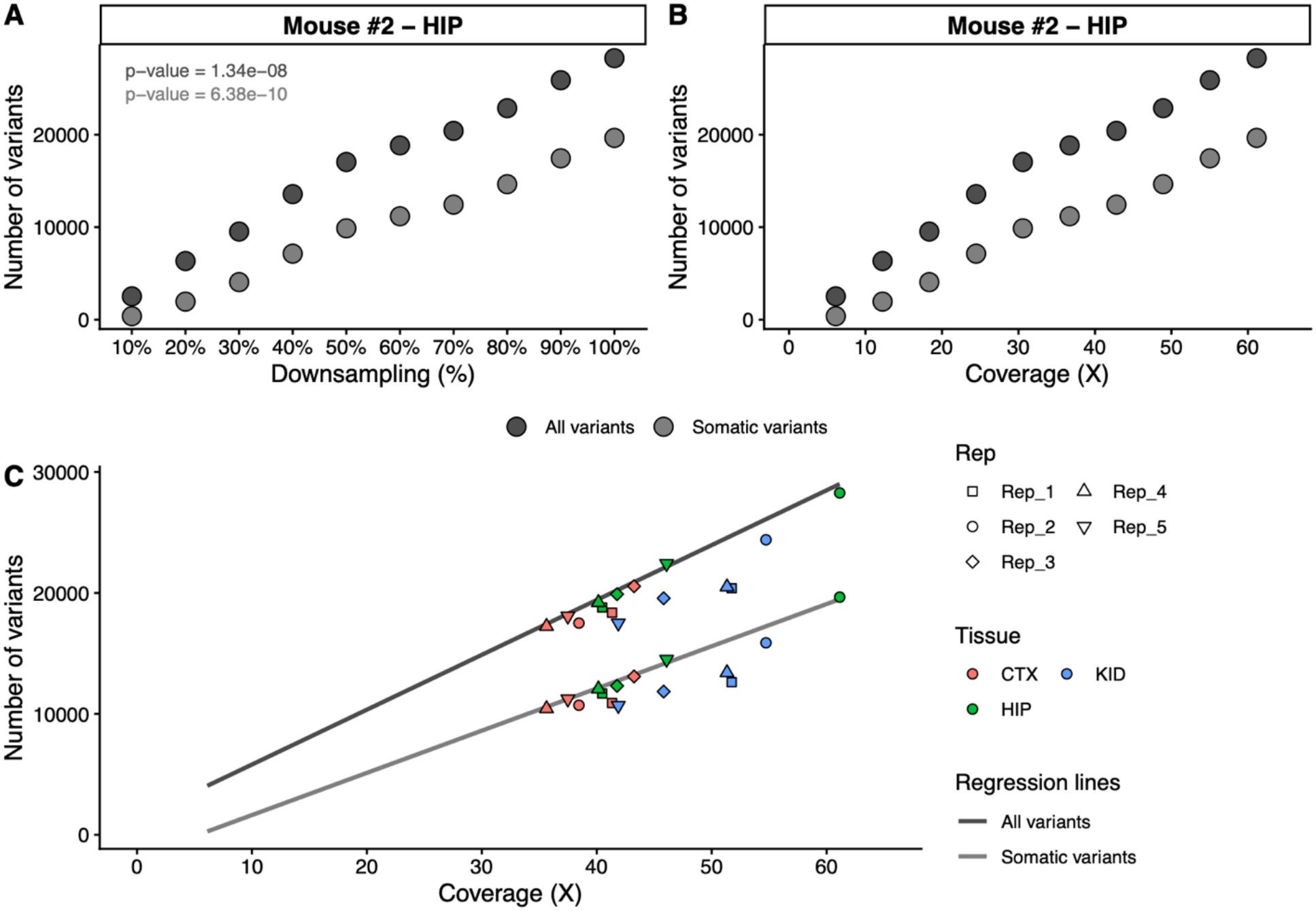
(**A**) Number of structural variants identified by *Sniffles2* as a function of down-sampling percentage of the largest sample in the dataset (HIP #2). Somatic variants are depicted in light grey, the total set of variants is depicted in dark grey. (**B**) Same as in (**A**), with the number of variants plotted as a function of sequencing coverage (X). (**C**) Same as in (**B**), separated by tissue of origin and replica.

**Supplementary Fig. S3.**
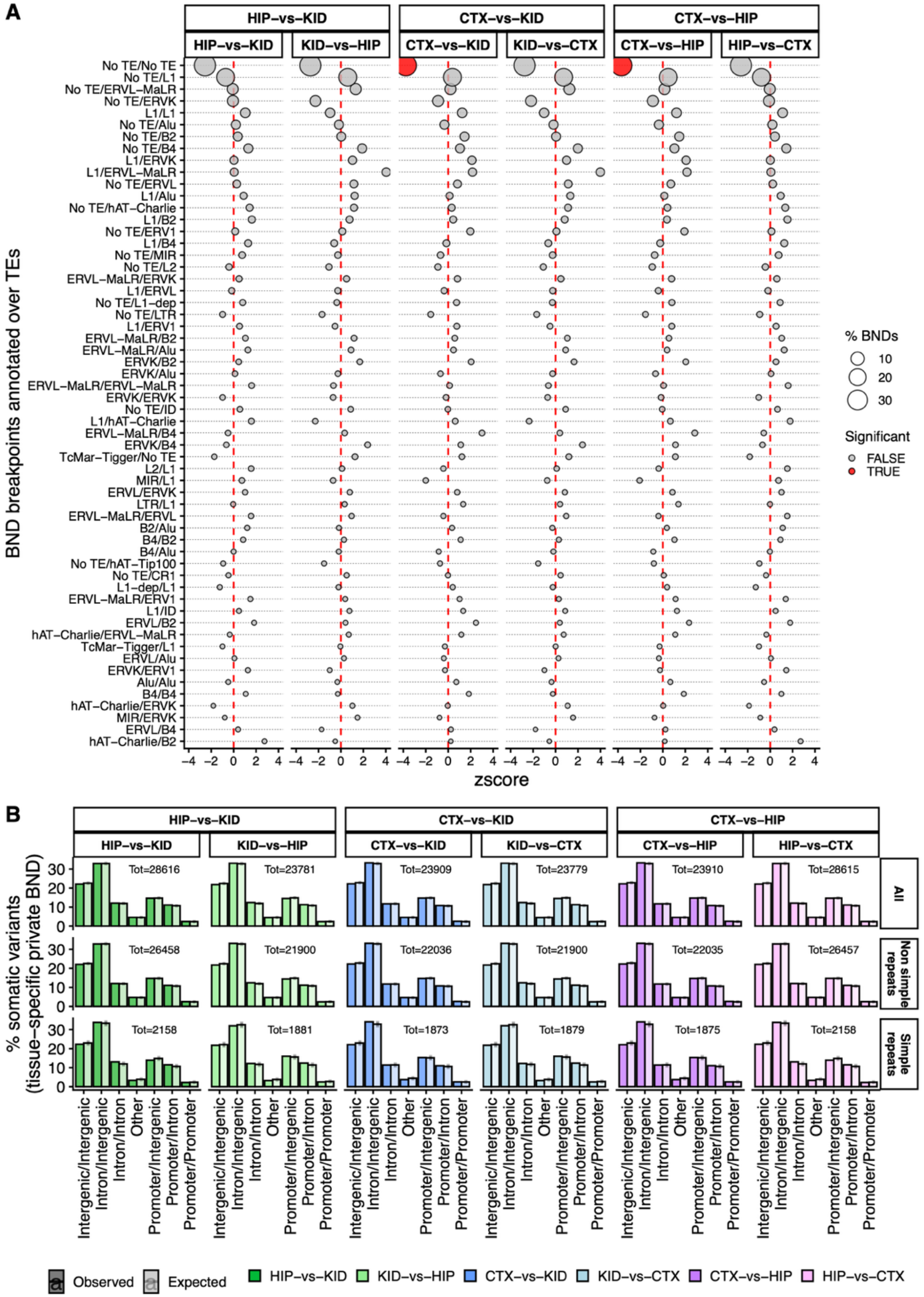
(**A**) Share of tissue-specific somatic private BNDs occupying TE family loci. Tissue-specific somatic private BNDs were overlapped with TE coordinates. The same analysis was repeated 1,000 times randomly shuffling both BND breakpoints across the murine genome. Expected results were obtained by randomly shuffling both BND breakpoints across the murine genome for 1,000 times. Z-score was then calculated, converted to p-value and FDR-corrected. Expected bars indicate mean +/- standard deviation. (**B**) Share of tissue-specific somatic private BNDs occupying each genomic feature category. BNDs are composed by two breakpoints, as such, the genomic features are reported as the combination of two genomic features. Z-statistic was calculated as in (A).

**Supplementary Fig. S4.**
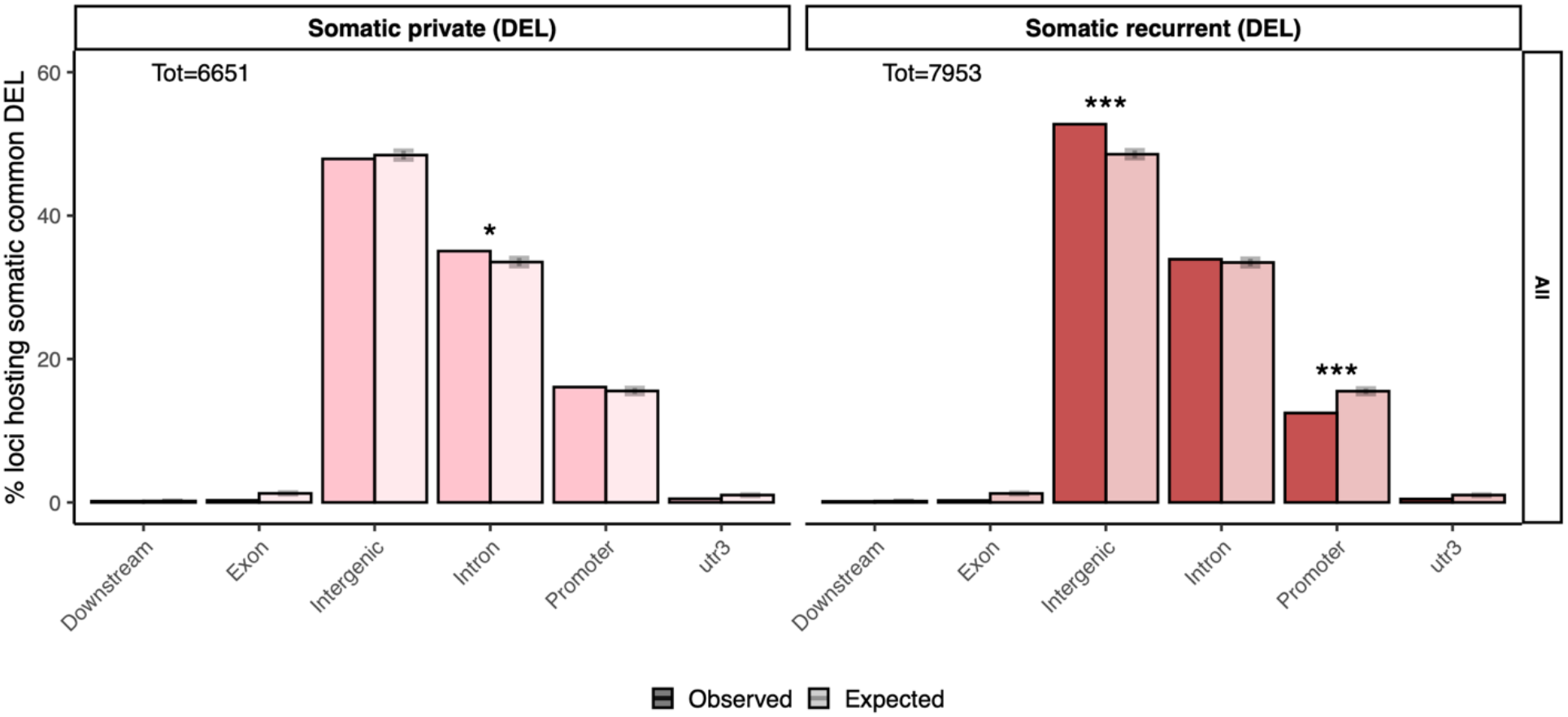
(**A**) Annotation compared to genomic features of the genomic loci hosting common private or recurrent somatic DEL. Expected results were obtained by randomly shuffling the loci across the murine genome for 1,000 times. Z-score was then calculated, converted to p-value and FDR-corrected. Expected bars indicate mean +/- standard deviation.

**Supplementary Fig. S5.**
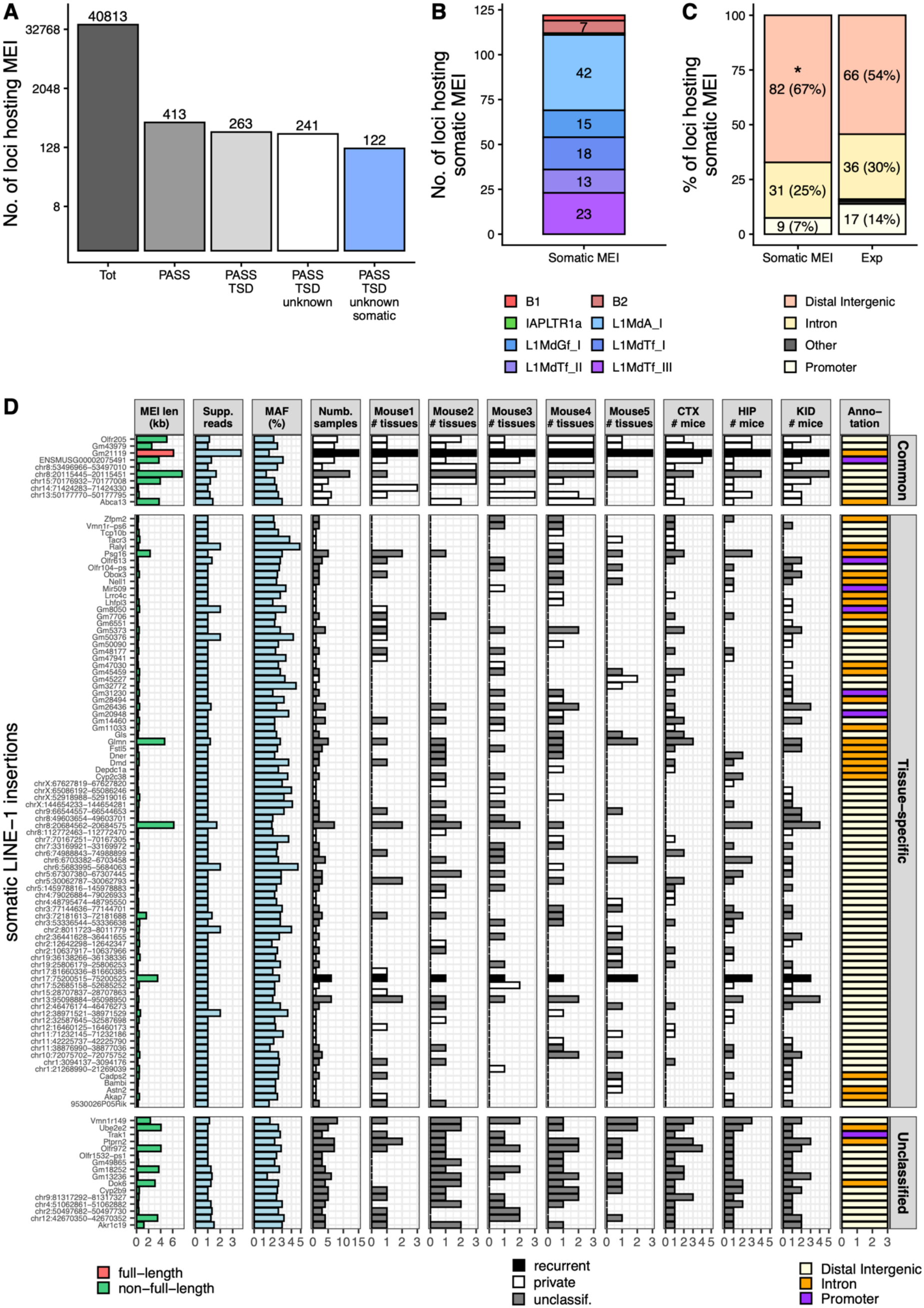
(**A**) Total number of genomic loci hosting somatic retrotransposition events in at least one sample. The final set of *bona fide* retrotransposition events comprised events classified as PASS, supported by target site duplication (TSD), not overlapping known non-reference TE insertions and classified as somatic (*i.e.*, MAF<5% in all the samples harbouring the TE insertions). (**B**) TE subfamily classification of each of the 122 *bona fide* somatic TE insertions. (**C**) Localization respect to genomic features of the 122 *bona fide* somatic TE insertions compared to random expectation (1,000 random shuffling of the 122 TE insertion genomic coordinates). (**D**) Somatic LINE-1 insertions in the 15 sequenced tissues and samples. Columns report: the length of the insertion in kbp, number of supporting reads, MAF, number of samples carrying the LINE insertion, number of tissues carrying the LINE-1 insertion (1, 2 or 3) for all the sequenced mice (Mouse1, Mouse2, Mouse3, Mouse4, Mouse5), number of mice carrying the LINE-1 insertion in each tissue (CTX, HIP and KID) and the genomic feature annotation of the LINE-1 insertion. Each genic LINE-1 insertion is associated to a gene, whose name is reported to the left of the figure. Intergenic LINE-1 insertions are associated to a given gene when located no further than 10 kbp from the gene. Otherwise, the genomic coordinates of the LINE-1 insertion site are reported. Full-length LINE-1 insertions are colored in red (first column), non-ful-length in green. Private LINE-1 insertions are colored in white, recurrent in black and unclassified in grey (columns 4^th^ to 12^th^). LINE-1 insertions in genic promoters are colored in purple, orange when intronic and light yellow when intergenic (last column).

## Supplementary Tables

**Table S1**: VCF format file from *Sniffles2* combined variants identification (all the variants, somatic and not). The file contains 146,995 entries. While parsing the VCF file, 16 duplicated variants were removed and 1,216 variants located on scaffolds or chrM were removed, obtaining a final number of variants of 145,763, as indicated in Fig. 1B.

**Table S2**: BED format file containing the final set of 116,278 somatic events. This corresponds to the 124,049 somatic variants reported in Fig. 1C, less the 7,771 somatic events removed as not classified as either common or tissue-specific.

**Table S3**: GO results - somatic private tissue-specific BND. This refers to results plotted in Fig. 3C.

**Table S4**: GO results - somatic private and recurrent common DEL. This refers to results plotted in Fig. 4D.

**Table S5**: Illumina validation of the variants detected by *Sniffles2* in CTX mouse #2 (10,819 somatic and 6,840 germline variants). This refers to results plotted in Fig. 5A, B, C, D, E and F.

**Table S6**: detection of variants from ONT WGS reads simulated from the murine reference genome.

